# Metabolic flexibility of diazotrophs and denitrifiers

**DOI:** 10.64898/2026.12.22.776275

**Authors:** Subhadeep Chowdhury, Matthew J. Church, Rachel A. Foster, Sawyer J. Balint, Peter M. Groffman, Douglas G. Capone, Daniel Segrè, Robinson W. Fulweiler

## Abstract

Nitrogen availability regulates primary production and Earth’s climate, yet the metabolic architectures underlying biological nitrogen fixation and denitrification remain poorly understood. By mapping the metabolic potential of 10,872 high-quality unique genomes across cultured and uncultivated diazotrophs and denitrifiers, we found that nitrogen-cycling functions frequently extend beyond canonical guild boundaries: 7% of all genomes simultaneously encode nitrogen fixation, denitrification, and nitrogen recycling. Further, more than half of diazotrophs and denitrifiers encode nitrate reduction to ammonium, indicating widespread nitrogen recycling capacity across both guilds. In addition to nitrogen metabolism, 59% of diazotrophs and 24% of denitrifiers genomes encode at least one carbon fixation pathway, revealing widespread mixotrophic potential. Multifunctional and mixotrophic organisms were associated with higher bioenergetic investment, supporting a shift from taxonomy-defined to metabolically centered guilds. Our results reveal the metabolic plasticity of nitrogen-cycling microorganisms and its potential implications for global nitrogen and carbon fluxes.

---

The bioavailability of nitrogen shapes global primary production, carbon cycling, and climate feedback^1–3^. Nitrogen is essential for proteins, nucleic acids, and other cellular components, and its cycling between oxidized and reduced forms couples microbial metabolism to energy flow through ecosystems and shapes global biogeochemical dynamics^1^. Biological nitrogen fixation and denitrification are the two primary pathways of nitrogen gain and loss, respectively, each tightly coupled with microbial energy metabolism and redox chemistry. Both pathways are mediated by phylogenetically diverse microorganisms that have functional strategies suited to distinct environmental constraints. However, the metabolic potential of the microbes responsible for nitrogen fixation and denitrification remains incompletely resolved, limiting our ability to understand their full contributions to global biogeochemical cycling and forecast their response to future environmental changes^3–5^.

Biological nitrogen fixation supplies ∼300-400 Tg N yr^-1^of reactive nitrogen, although estimates vary considerably among studies. Terrestrial and inland/coastal aquatic systems together contribute approximately half of BNF, with terrestrial ecosystems accounting for ∼121 Tg N yr^-1^ ^6^ and inland and coastal waters responsible for ∼ 40 Tg N yr^-1^ ^7^.Open ocean ecosystems contribute ∼200 Tg N yr^-1^ ^8^ .Denitrification offsets a comparable magnitude of fixed nitrogen to the atmosphere globally (∼300-500 Tg N yr^-1^)^2^. This nitrogen loss is distributed across marine and terrestrial environments, with substantial contributions from oxygen-deficient water columns and organic-rich sediments (∼200-300 Tg N yr^-1^) ^9–11^. The nitrogen cycle is often described as dynamic with both nitrogen fixation and denitrification pathways inherently tied to environmental conditions. Yet it remains challenging to predict the impact of local and global perturbations on these pathways as well as subsequent downstream ecosystem consequences. We propose that quantifying the metabolic capabilities of diazotrophs and denitrifiers is an important step towards an improved understanding of these pathways and nitrogen cycling as a whole.

To better constrain the metabolic strategies of diazotrophs and denitrifiers, we used a genome-resolved framework to map the metabolic potential of nitrogen fixers (or diazotrophs) and denitrifiers at a global scale. Using AnnoTree v2^12^, the Genome Taxonomy Database (GTDB, release r226)^13^ and METABOLIC v4 pipeline^14^, we analyzed 10,872 high-quality unique genomes, including uncultivated lineages that remain underrepresented in Earth system models. Using diagnostic marker genes and pathway completeness across nitrogen transformations, carbon fixation, energy metabolism, and redox-linked traits, we identified diazotrophs and denitrifiers while distinguishing complete from partial pathways and reconstructed their broader metabolic repertoires. These genome-scale inventories provide a more complete metabolic foundation for incorporating when, where, and why denitrification, or nitrogen fixation, occurs and will ultimately aid in the improvement of global biogeochemical models.

## Results

### Metabolic capabilities of diazotrophs and denitrifiers

We quantified and compared the metabolic processes globally associated with diazotrophs and denitrifiers (Fig. 1, Supplementary Table 1 & 2). Based on the genomic evidence of specific metabolic functions associated with different lifestyles, we classified these organisms into three carbon-energy acquisition categories: “photoautotrophs” defined by *psa*AB (the gene that encodes for photosystem I); “mixotrophs” defined by inorganic and organic carbon metabolism; and “heterotrophs” defined by the absence of both *psa*AB and detectable carbon fixation pathways.

**Figure 1:**
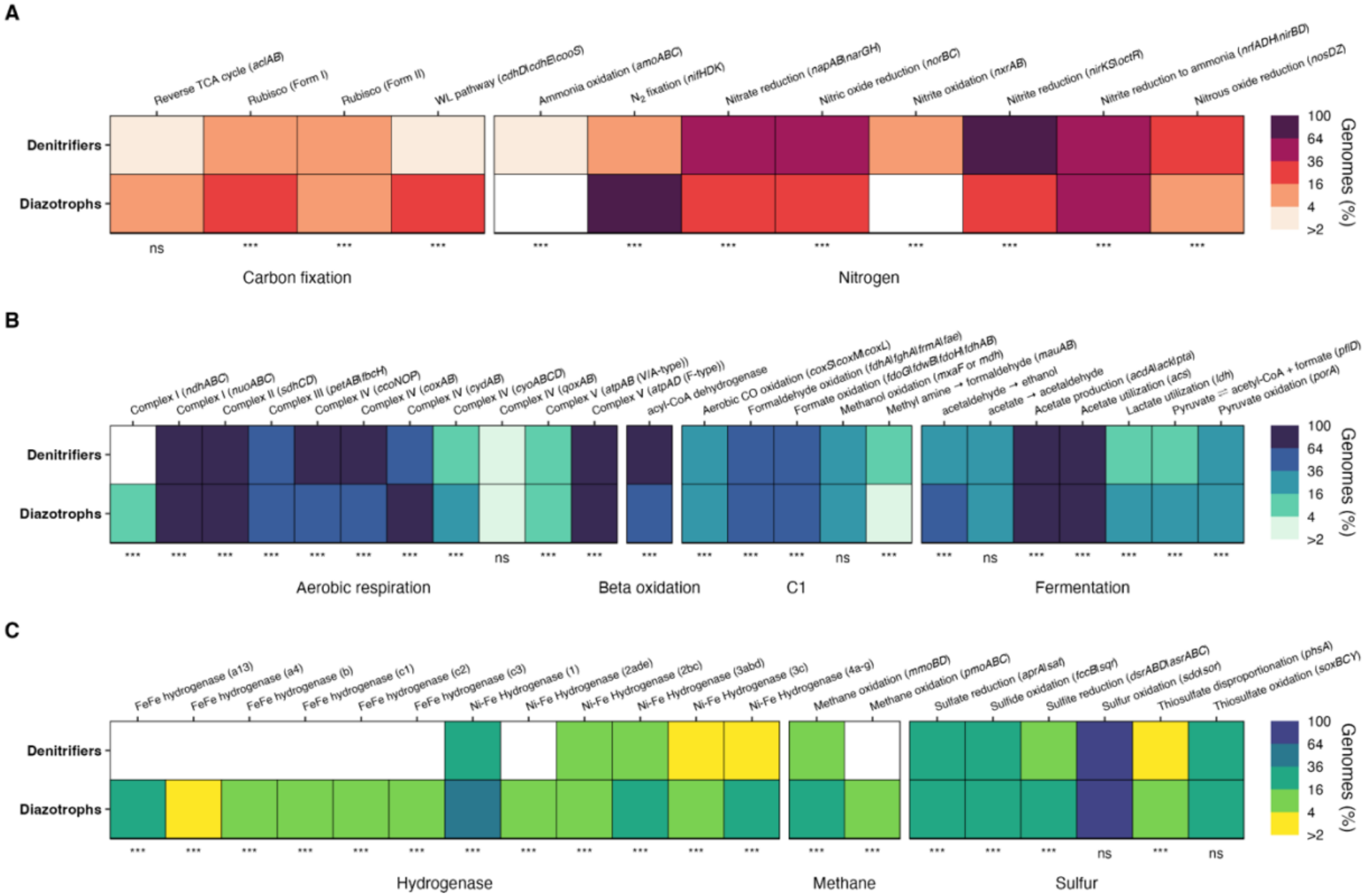
Metabolic potential of diazotrophs and denitrifiers. Overview of key metabolic pathways (A-carbon, nitrogen, B-C-energy metabolism) and gene markers identified across the genome of representatives of diazotrophs and denitrifiers. Color indicates the percentage of genomes within each guild encoding the corresponding function, on the scale shown. Asterisks below each function denote the significance of the difference in prevalence between diazotrophs and denitrifiers, assessed by a two-tailed Fisher’s exact test with Bonferroni correction for 138 functional comparisons (α = 0.05/138 = 3.6 × 10^-4^): ***p < 0.001, **p < 0.005, *p < 0.05, ns - not significant.

We refer to these categories as putative, genome-defined carbon-energy acquisition guilds: they describe metabolic potential, not demonstrated pathway expression or activity. Among diazotrophs, 7% are photoautotrophs, 52% mixotrophs, and 41% heterotrophs. Denitrifiers were mostly heterotrophic in nature (76%), with the remaining (24%) classified as mixotrophs (Extended Data Fig. 1). Many denitrifiers only carry out part of the respiratory pathway and may be performing other "services," such as removal of toxic nitric oxide^5,15^. Metabolic profiling revealed that diazotrophs and denitrifiers differ in both nitrogen-cycling capacity and energy-carbon acquisition strategies. Diazotrophs are more metabolically flexible than denitrifiers and employ a broader metabolic potential to offset the energy requirements (Fig. 1).

Nitrogen fixation is ATP-intensive and reductant-demanding and requires iron-sulfur clusters and a metal-rich nitrogenase active site, typically containing iron and molybdenum. By contrasts, denitrification uses nitrogen oxides as terminal electron acceptors for anaerobic respiration, partially compensating the energetic demand despite requiring electron donors^16–18^. Nitrogenase reduces triple-bonded N_2_ and is oxygen (O_2_) sensitive, but these constraints are moderated in energy-rich, low-O_2_ habitats such as sediments, whale falls, or host-associated environments, where electron donors are abundant and exposure to O_2_ is limited. Yet substantial nitrogen fixation also occurs in the oxygenated open ocean, where sunlight can support energy generation, and diazotrophs employ strategies to protect nitrogenase from O_2_ ^19^. Denitrification is a community effort, as many denitrifiers only carry out part of the respiratory pathway (Supplementary Fig. S1;^15^). However, denitrification routes electrons through respiratory electron-transport chains to reduce nitrogen oxides, generating proton motive force and supporting ATP synthesis under low O_2_ and electron donor replete conditions. These contrasting energetic and redox constraints imply that diazotrophs and denitrifiers must rely on distinct, but partially overlapping, metabolic strategies. Diazotrophs encode broader hydrogen metabolism, carbon fixation, sulfur redox pathways, Fe (III)-reduction, and extracellular electron-transfer capacity. In contrast, denitrifiers have more limitations on their metabolic capacity using H_2_ and reduced sulfur compounds to respire organic carbon during nitrogen-oxide reduction. Thus, diazotrophs and denitrifiers are distinguished not simply by auxiliary pathways but by how these pathways are coupled to electron transfer, respiratory metabolism, and cellular redox balance (Fig. 1).

To further explore how variability in the metabolic capabilities of diazotrophs and denitrifiers reflect their divergent ecological strategies, we implemented a random forest classification model using genome-resolved metabolic annotations as predictors to identify the functional traits that best discriminate between these two groups. Our model separated diazotrophs from denitrifiers with 95% classification accuracy, indicating strong functional separation based on divergent metabolic features (Extended Data Fig. 2). Hydrogen metabolism was the strongest discriminator, followed by carbon fixation, fermentation, and sulfur-reduction pathways, which were more prevalent in diazotrophs, and high-affinity terminal oxidases, which were more prevalent in denitrifiers. Thus, diazotrophs and denitrifiers differ not only in their canonical nitrogen transformations but also in broader redox architectures: diazotrophs are distinguished by hydrogen-linked redox balancing, anaerobic carbon and sulfur metabolism, whereas denitrifiers show a more respiration-centered profile.

#### Hydrogen metabolism emerges as a major axis of functional divergence, underpinning distinct redox strategies

Comparative genomic profiling revealed hydrogen metabolism as a major axis of functional divergence between diazotrophs and denitrifiers (Fig. 1). Hydrogen metabolism is mediated primarily by NiFe hydrogenases, which catalyze H_2_ uptake, and FeFe hydrogenases, typically associated with H_2_ production^20^. Diazotrophs showed higher hydrogenase prevalence and diversity than denitrifiers, with most encoding at least one NiFe hydrogenase (72%), dominated by group 1 (55%), consistent with its role in recycling H_2_ produced by nitrogenase. FeFe hydrogenases were also more prevalent in diazotrophs (24%) than denitrifiers (2%), whereas only 27% of denitrifiers genomes encoded any NiFe hydrogenase. During nitrogen fixation, nitrogenase produces H_2_ as an obligate by-product, which can dissipate reducing power and inhibit nitrogenase activity, necessitating efficient H_2_ turnover for sustaining nitrogen fixation^21^. The prevalence of chemotrophic energy metabolism and heterotrophic carbon use among diazotrophs suggests that many rely on hydrogen-mediated redox balancing rather than photosynthetic compartmentalization or O_2_ removal strategies used by cyanobacteria. In this context, FeFe hydrogenases likely facilitate H_2_ production and redox equilibration, whereas NiFe hydrogenases enable H_2_ recycling and coupling to electron transport under fluctuating O_2_ and carbon-limited conditions^20,22^. By contrast, denitrifiers primarily use NiFe hydrogenases to oxidize H_2_ as an electron donor for respiratory metabolism^16^. Together, these patterns indicate that hydrogen metabolism underpins distinct hydrogen-coupled redox strategies in diazotrophs and denitrifiers.

#### O_2_ metabolism as energy production and redox control

Oxidative phosphorylation is classically organized into five functional complexes, mediating electron transfer, proton translocation, and ATP synthesis during aerobic respiration. We found that conservation of these five complexes is highly uneven in both guilds (Extended Data Fig. 3). Complex V (ATP synthase) was the most conserved component, present in 98% of diazotrophs and 96% of denitrifiers, mostly encoding the canonical F-type H⁺-translocating enzyme (*atp*AD; 95%/92%). A smaller fraction carried the alternative V/A-type ATP synthase (*atp*AB; 10%/6%), mainly archaea, which almost universally encoded A-type ATP synthase, whereas bacterial *atp*AB carriers are mainly present in *Clostridia, Deinococcota* and *Anaerolineae*. Complex IV was also widespread, detected in ∼86% of diazotrophs and ∼97% of denitrifiers, indicating broad retention of oxygen-reducing capacity (Fig. 1). Terminal oxidase composition differed between guilds: diazotrophs most often carried high-affinity bd-type cytochrome oxidases, whereas denitrifiers were dominated by high-affinity cbb_3_- and low-affinity caa_3_-type oxidases. By contrast, upstream electron-donating complexes were less conserved, and Complex III was the least conserved component in both guilds. Most organisms used NADH-quinone oxidoreductase as Complex I, whereas NADPH-quinone oxidoreductase was rare in diazotrophs and absent in denitrifiers.

Only 38% of diazotrophs and 47% of denitrifiers encoded the complete canonical five-complex oxidative phosphorylation set. Complete five-complex aerobic respiratory machinery was largely restricted to *Pseudomonadota* in both guilds, suggesting strong phylogenetic structure. In diazotrophs, complete carriers were mainly *Alpha-* (50%) and *Gammaproteobacteria* (39%), with a smaller contribution from *Desulfuromonadia* (7.4%). Notably, 63% of diazotrophic *Desulfuromonadia* encoded the complete set, comparable to *Gammaproteobacteria* and significantly above the guild-wide background frequency (Odds Ratio = 2.96; p < 0.001). Among genomes missing one complex, Complex III was absent in 60-65% of cases. Phototrophic cyanobacteria uniformly lacked Complex III, consistent with respiratory electron transport sharing the plastoquinone pool and cytochrome b_6_f complex with photosynthesis^23^. In contrast, Complexes I, IV, and V were retained in nearly all cyanobacterial genomes, consistent with respiratory O_2_ scavenging^24^. Habitat effects were weaker than phylogeny, although host-associated diazotrophs were more frequent among complete carriers than in the guild overall (27% versus 20%), consistent with the need to sustain respiratory ATP production while maintaining microxic conditions during symbiotic nitrogen fixation^25^.

#### Methane cycling is lineage-restricted, reflecting facultative redox flexibility rather than a core metabolic trait

Methane metabolism was more prevalent in diazotrophs than denitrifiers (Fig. 1). Soluble methane monooxygenase (sMMO) was detected in ∼18% of diazotrophs and ∼14% of denitrifiers, indicating lineage- and habitat-specific methane oxidation properties of *Gamma-* and *Alphaproteobacteria*, particularly in freshwater and host-associated habitats. Particulate methane monooxygenase (pMMO) was rare, occurring in ∼5% of diazotrophs, suggesting more of a limited membrane-bound methane oxidation pathway (Extended Data Fig. S4-5). Methanogenesis was also rarely detected in diazotrophs, mostly restricted within methanogenic archaea. Together, these patterns suggest that methane metabolism is not a core trait of diazotrophs or denitrifiers but reflects ecologically structured, lineage-dependent redox flexibility across specific niches.

#### Sulfur metabolism is streamlined toward nitrate respiration in denitrifiers but diversified as a redox-buffering network in diazotrophs

Sulfur metabolism showed shared core functionality but distinct specialization between diazotrophs and denitrifiers (Fig. 1; Extended Data Fig. 4-5). Sulfur and thiosulfate oxidation were common across both groups and diverse habitats, including freshwater, marine, and sediment, suggesting shared capacity to couple reduced sulfur compounds to respiratory electron flow. Denitrifiers have a more focused sulfur repertoire, with sulfur and thiosulfate oxidation linked primarily to nitrate reduction and concentrated within *Gamma*-, *Alphaproteobacteria*, *Bacteroidota*, and *Chloroflexota* (Extended Data Fig. S5), consistent with tight coupling between sulfur oxidation and respiratory denitrification^26^. However, under certain sulfidic conditions, sulfide can inhibit denitrification and favor DNRA, redirecting nitrate reduction from N_2_ production towards ammonium^27^. By contrast, diazotrophs have a more diverse sulfur metabolism (e.g., sulfide oxidation, sulfate and sulfite reduction, and thiosulfate disproportionation), distributed across *Gamma*- and *Alphaproteobacteria*, *Desulfobacterota*, *Cyanobacteria*, and *Bacillota* (Extended Data Fig. S5). This bidirectional sulfur redox capacity was most pronounced in freshwater and sediment habitats (Extended Data Fig. S4), consistent with flexible electron buffering under fluctuating redox conditions^26^. Together, these patterns indicate that sulfur metabolism in denitrifiers is streamlined toward nitrate respiration, whereas in diazotrophs it forms a broader redox-balancing network integrating multiple sulfur transformation pathways.

#### Iron reduction and extracellular electron transfer distinguish diazotroph metal-cycling potential

Comparison of iron and manganese-cycling capacities revealed pathway-specific differences in metal-utilization potential between diazotrophs and denitrifiers (Extended Data Fig. 6). Genes associated with microbial Fe(III) reduction and extracellular electron transfer (*dmk*A/*dmk*B, *fmn*A/*fmn*B, *eet*A/*eet*B, *ppl*A) and outer-membrane cytochromes were more prevalent in diazotrophs than denitrifiers, with *fmn*A and *eet*AB showing 3-5 folds higher genome prevalence. This pattern suggests that EET-dependent Fe(III) reduction is a prominent feature of diazotroph metal metabolism and may reflect the high cellular Fe demand imposed by nitrogenase FeMo cofactors and iron-sulfur clusters^28^. By contrast, iron-oxidation genes showed a mixed distribution, with *cyc*2 and *mto*A more prevalent in diazotrophs, *cyc*1 and *fox*Z more common in denitrifiers, and *fox*A/*fox*B undetected in either group. By contrast, broadly conserved respiratory components, including *dmk*A, *dmk*B, and *ndh*2 showed little difference between groups, consistent with core electron-transport roles rather than metal-specific specialization^29^. Manganese-oxidase genes were rare in both guilds and showed only small differences, indicating that manganese oxidation distinguishes diazotrophs and denitrifiers less clearly than iron reduction. Metal-cycling genes associated with redox transformations and extracellular electron transfer detected mainly in *Pseudomonadota* in both guilds, with additional contributions from *Desulfobacterota* in diazotrophs and *Bacteroidota*/*Chloroflexota* in denitrifiers. Together, these results identify dissimilatory iron reduction and extracellular electron-transfer capacity, rather than iron or manganese oxidation, as the principal metal-cycling features distinguishing diazotrophs from denitrifiers.

##### Multiple nitrogen transformation strategies: evidence of “nixotrophy” in diazotrophs and denitrifiers

Ecological theory increasingly views microbial nitrogen cycling not as a set of rigid functional guilds but as an interconnected metabolic network in which individual taxa can encode multiple nitrogen transformations and shift among them as environmental conditions change^4,30,31^. Our genome-resolved analysis of 10,872 genomes from diazotrophs and denitrifiers provides quantitative support for this framework, showing that nitrogen gain, loss, and recycling pathways frequently co-occur within the same organism rather than being restricted to discrete guilds (Fig. 2). Most notably, 57% of diazotrophs and 51% of denitrifiers encoded genes for dissimilatory nitrate reduction to ammonium (DNRA), while diazotrophs also retained partial denitrification pathways and a smaller subset of denitrifiers retained nitrogen fixation potential. Nitrite reduction among diazotrophs and denitrifiers is more often associated with assimilation, potentially supplying ammonium for biomass production, than with dissimilatory respiratory electron transfer (Supplementary Fig. 2). These multifunctional genomic architectures were most common in *Gamma-*, *Alphaproteobacteria, Desulfobacterota*, and *Bacteroidota* and spanned freshwater, marine, host-associated, and engineered ecosystems, indicating that multifunctional nitrogen metabolism is both phylogenetically widespread and environmentally structured. These patterns suggest that nitrogen transformations are embedded within redox-responsive metabolic hierarchies rather than functioning as isolated pathways. We hypothesize that this genomic multifunctionality creates the potential for context-dependent partitioning among the three major nitrogen fates: gain, loss, and recycling. Nitrogen fixation may be favored under nitrogen limitation, and denitrification under nitrate-replete respiratory conditions, and DNRA under strongly reducing, carbon-rich conditions that promote nitrogen retention and dissipation of excess reducing power, consistent with ecological theory for nitrate reduction pathways^32^. Thus, nitrogen-cycling pathways appear less as fixed guilds than as components of a flexible genomic signature for nitrogen gain, loss, and recycling. Their frequent co-occurrence across phylogenetically and environmentally diverse habitats provides quantitative support for a context-dependent model of microbial nitrogen cycling.

**Figure 2:**
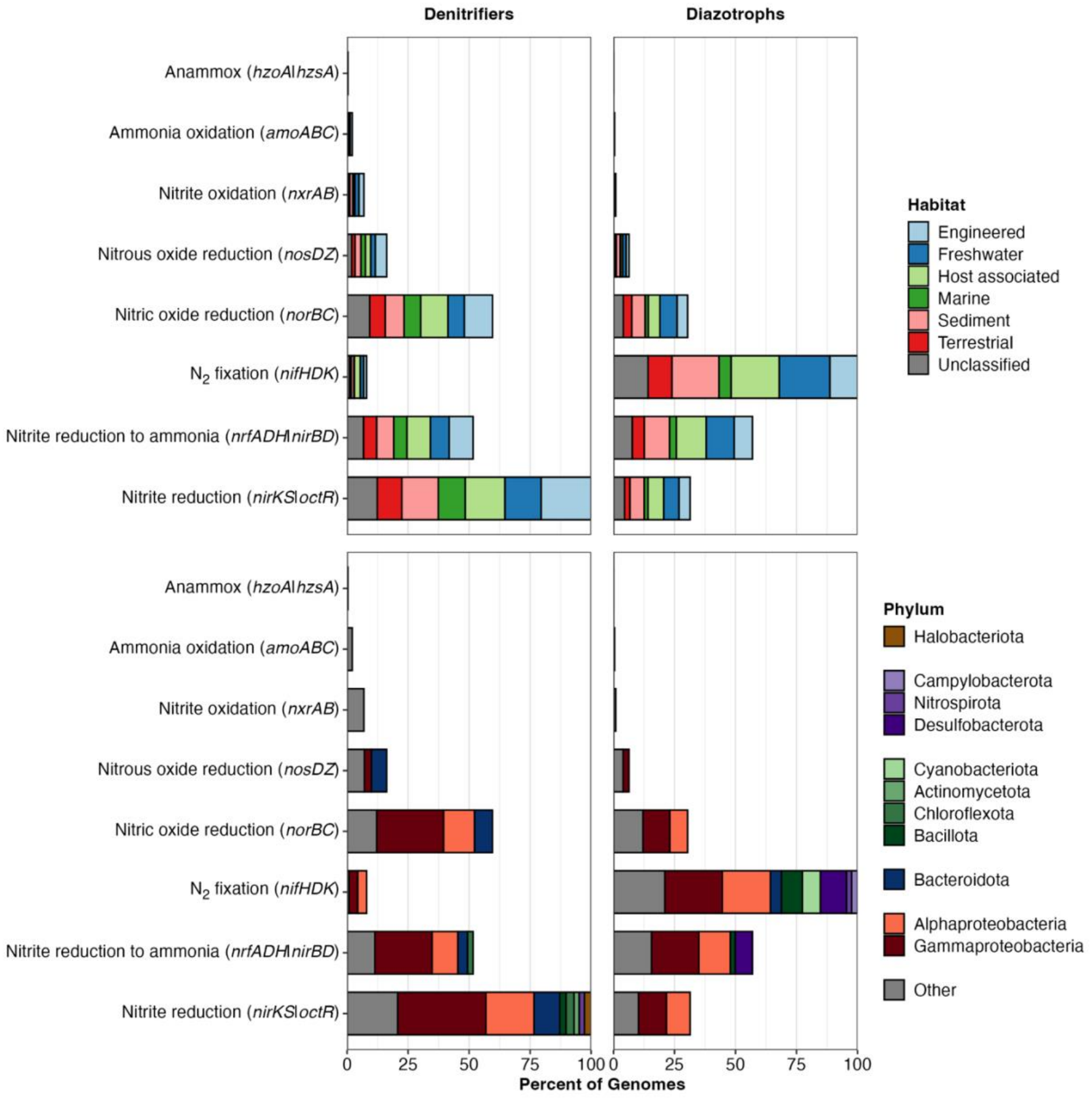
Nixotrophy (multiple nitrogen acquisition strategies) within diazotrophs and denitrifiers across habitat and phylogeny. For proteobacteria we represented in class level (Alpha-, Gammaproteobacteria), and when a phylum is less than 2% in abundance, it is considered as "Others" for better visualization.

To capture this broader functional architecture, we propose the term ’Nixotrophs’ as microorganisms that encode the potential for multiple nitrogen transformations within a single genome, analogous to how mixotrophs combine different carbon acquisition strategies. In our dataset, nixotrophy spans a gradient of integration that includes diazotrophs and denitrifiers encoding DNRA and a more metabolically integrated group encoding nitrogen fixation, denitrification, and DNRA simultaneously (Fig. 2). Multifunctionality among denitrifiers can coexist with incomplete denitrification phenotypes, in which pathway steps are partitioned among interacting organisms and may serve functions beyond energy generation, including detoxification of reactive nitrogen intermediates^33^. Nixotrophs encoded broader energy-acquisition and redox-linked pathways than classical diazotrophs and denitrifiers, including NiFe hydrogenases, methane monooxygenases, sulfur oxidation and reduction pathways, carbon fixation, C1 metabolism, and urea utilization (Extended Data Fig. 7). These functions were most broadly represented in genomes encoding nitrogen fixation, denitrification, and DNRA together, indicating that the most integrated nitrogen-cycling organisms also occupy the broadest carbon-energy-redox metabolic space. Nixotrophy therefore extends beyond multifunctional nitrogen transformation alone and reflects deeper coupling between nitrogen cycling, energy metabolism, redox balance, and carbon acquisition.

##### Mixotrophy links carbon fixation with nitrogen redox transformations in diazotrophs and denitrifiers

Carbon fixation capacity was detected in 59% of diazotrophs and 24% of denitrifiers within photoautotrophic, non-phototrophic organisms (Extended Data Fig. 1), indicating that mixotrophic potential is a widespread strategy in both guilds. Because these assignments are based on pathway markers, mixotrophic potential here refers to the genomic capacity for flexible carbon fixation rather than confirmed simultaneous or obligate autotrophic activity. This is ecologically notable because carbon fixation is energetically costly, and its potential may be advantageous where organic carbon is limited and suitable energy sources are available; additionally, light is required for photoautotrophic strategies. Electrons derived from hydrogen, sulfur compounds, and other reduced substrates can feed shared intracellular carrier pools, supporting respiratory ATP generation, carbon fixation, and nitrogen transformations, including the high reductant demand of nitrogenase^16^. Electron bifurcation may further support bioenergetic efficiency by coupling exergonic and endergonic redox reactions while maintaining reduced ferredoxin pools^34^, while mixotrophy may function as a conditional electron sink that stabilizes intracellular redox balance when terminal electron acceptors or organic substrates fluctuate^35^. We therefore interpret mixotrophy as genome-encoded potential for flexible coupling between carbon assimilation, energy metabolism, and nitrogen cycling.

Of the seven carbon fixation pathways assessed, genomic potential was dominated by the Wood-Ljungdahl (WL), Calvin-Benson-Basham (CBB) Form I, CBB Form II, and reverse TCA pathways, which differed markedly between the diazotrophs and denitrifiers (Fig. 3). The WL pathway occurred far more frequently in diazotrophs than denitrifiers (25% versus 2%; odds ratio = 14.1). This pattern is consistent with the strictly anoxic niche of the WL pathway, whose core carbon monoxide dehydrogenase/acetyl-CoA synthase complex and corrinoid iron-sulfur proteins are irreversibly inactivated by O_2_^36^. The CBB cycle was also more prevalent in diazotrophs compared to denitrifiers, both the Form I (25.9% versus 13.3%) and Form II (10.8% versus 6.5%), whereas denitrifiers mainly encoded CBB Form I and, less frequently, the reverse TCA cycle, consistent with aerobic to microaerophilic redox conditions under which nitrate and nitrite respiration commonly occur^37^. Co-occurrence analysis further showed pathway-specific coupling with energy and redox metabolism (Extended Data Fig. 8). WL-positive diazotrophs frequently co-encoded sulfate reduction, formate oxidation, group 1 NiFe hydrogenases, and acetogenesis, consistent with anaerobic chemolithoautotrophic metabolism. In contrast, CBB-positive diazotrophs co-encoded terminal oxidases, sulfur oxidation, CO oxidation, and hydrogenases, suggesting aerobic or microaerophilic chemolithoautotrophic potential. Among denitrifiers, CBB Form I-positive genomes co-occurred with high-affinity terminal oxidases and nitrate reductases, whereas the smaller WL-positive subset was associated with sulfate reduction and CO oxidation. Thus, carbon fixation pathways are not simply present or absent across nitrogen-cycling guilds but are coupled to distinct redox and energy metabolisms.

**Figure 3:**
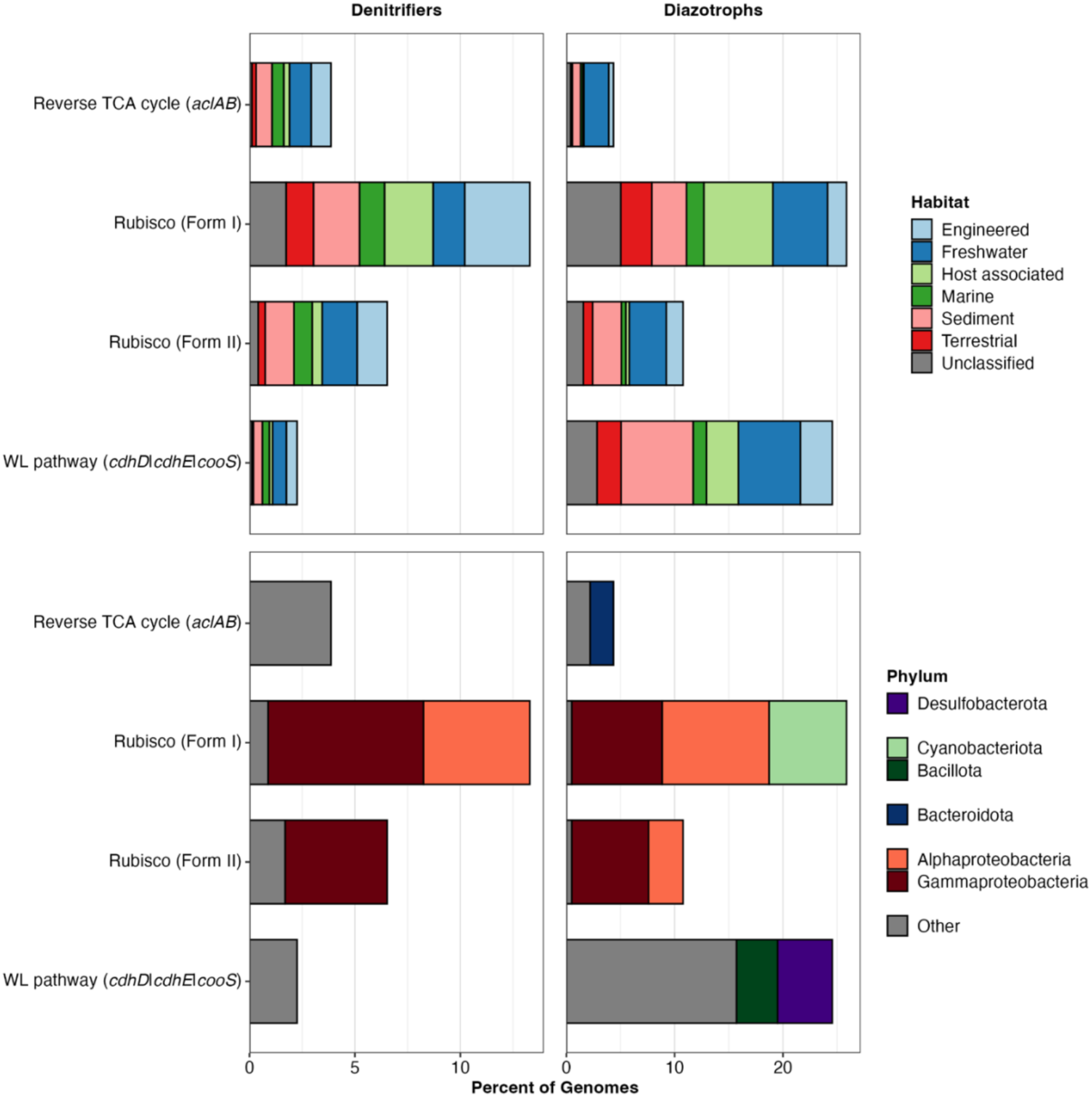
Mixotrophic potential among diazotrophs and denitrifiers across habitat and phylogeny. For proteobacteria we represented in class level (Alpha-, Gammaproteobacteria), and when a phylum is less than 2% in abundance, it is considered as "Others" for better visualization.

WL- and CBB-based carbon fixers occupied distinct ecological niches and phylogenetic patterns, with the WL pathway concentrated mainly in anaerobe-associated lineages, including *Desulfobacterota, Bacillota, Nitrospirota,* and *Halobacteriota* among diazotrophs, and *Chloroflexota, Planctomycetota, and Aquificota* among denitrifiers. By contrast, the CBB pathway was concentrated in *Cyanobacteriota* and *Pseudomonadota* among diazotrophs and *Pseudomonadota* and *Deinococcota* among denitrifiers, with very few genomes encoding both WL and CBB pathways (Extended Data Fig. 4-5). Habitat patterns were detectable but weaker than phylogenetic structure: WL-positive genomes were more frequent in sediment, freshwater, and marine environments, whereas CBB-positive genomes were more frequent in host-associated habitats, consistent with the aerobic context of many host-microbe associations and the O_2_ sensitivity of anaerobic carbon fixation. Together, these patterns indicate that carbon fixation strategy primarily reflects guild-level phylogenetic composition, with habitat further influencing the pathway prevalence - WL pathways in anoxic aquatic and sediment systems and CBB pathways in more oxygenated host-associated niches.

##### Combined nitrogen-cycling capability is associated with higher bioenergetic investment

To investigate whether the increasing functional integration of nixotrophs and mixotrophs carries a measurable energetic signature, we quantified genome-wide bioenergetic investment using a comprehensive energy index built from electron-donor and -acceptor pathway genes independent of those used to define guild membership. Higher index values indicate that a genome encodes more genes across the energy-metabolism modules, reflecting broader genomic bioenergetic capacity rather than measured energy expenditure or yield. Mean energy index increases with the degree of nitrogen-transformation integration, from denitrifiers (3.48 ± 2.06) through diazotrophs (4.91 ± 2.40) to nixotrophs (6.13 ± 2.64) and mixotrophs (6.87 ± 2.38) (Fig. 4a). The higher energy index of nixotrophs and mixotrophs relative to denitrifiers was independent of genome completeness (Spearman ρ = 0.06) and remained significant after adjusting for genome size and phylogenetic relatedness (linear mixed model with family as a random effect, all P < 0.005). Within families, the increase was associated with carbon fixation: nixotrophs lacking carbon-fixation pathways did not differ from diazotrophs, whereas genomes coupling nitrogen fixation, denitrification, and carbon fixation carried more energy-metabolism genes than their classical counterparts.

**Figure 4:**
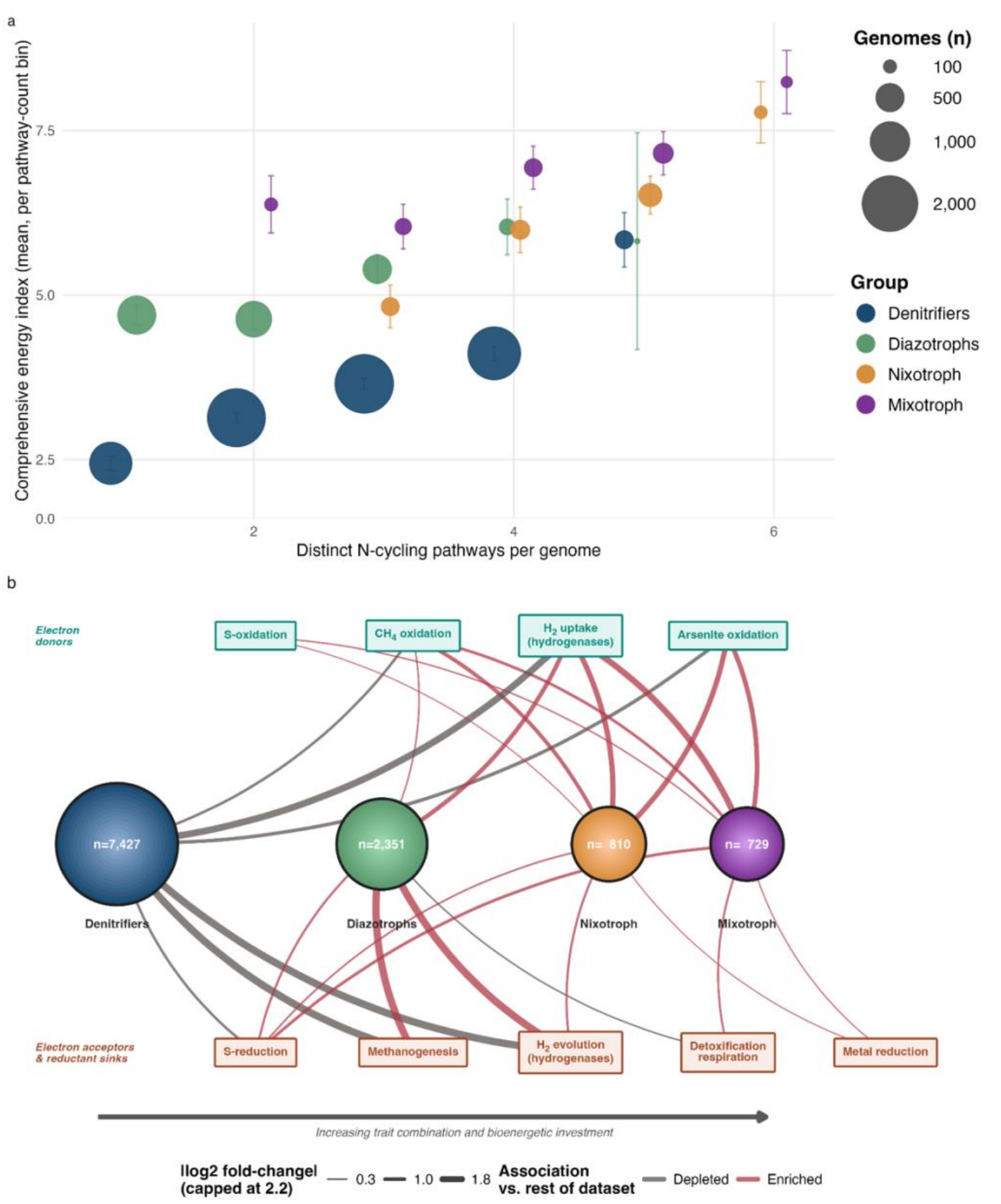
Combined nitrogen-cycling capability is associated with higher bioenergetic investment, driven by enrichment of specific electron-donor and -acceptor pathways. A) Mean energy index against the number of distinct N-cycling pathways per genome (0-6) for the four groups. Points show the mean per bin (size proportional to the number of genomes) with 95% confidence intervals; dashed lines mark each group’s overall mean. The energy index increased with N-cycling capability (Kruskal–Wallis H = 2,013.0, d.f. = 3, P < 0.001), and all pairwise differences were significant (Bonferroni-corrected P < 0.001; Cohen’s d 0.29–1.62). (B) Association map linking each group to the nine energy metabolism modules. Red and blue edges mark modules overrepresented or underrepresented in the group relative to the rest of the dataset; edge width is proportional to |log₂ fold-change|.

At the pathway level, hydrogen and methane oxidation were among the most highly connected energy-metabolism pathways associated with nitrogen-cycling guilds (Fig. 4b). Denitrifiers were significantly depleted across nearly every electron donor and acceptor pathway tested, consistent with a comparatively narrow metabolic profile. H_2_ uptake was more prevalent in diazotrophs, nixotrophs, and mixotrophs (odds ratios 3.6 to 13.4) and rare in denitrifiers (odds ratio 0.13), and methane oxidation followed the same pattern (odds ratios 1.3 to 2.5 versus 0.57). Diazotrophs additionally showed higher prevalence of H_2_ evolution (odds ratio 8.2), consistent with H_2_ recycling during nitrogen fixation, whereas mixotrophs also carried more sulfur-reduction, detoxification-respiration, and metal-reduction genes (odds ratios 1.6 to 2.7). The expanded bioenergetic repertoire of nitrogen-carbon integrators therefore centers on inorganic electron donors, particularly H_2_, that could supply reductant to both nitrogenase and autotrophic carbon fixation. Together, these results show that the higher energy index of nixotrophs and mixotrophs reflects a coordinated expansion of specific bioenergetic pathways, not simply a larger gene inventory.

## Discussion

The distribution of the nitrogen-fixing and denitrifying genetic frameworks within an appreciable fraction of individual organisms and within guilds as presented here clearly attests to the complex processes that have been ongoing in the development of current microbial populations on earth^38^. Specifically, our genome-resolved analysis shows that microbial nitrogen cycling is not organized into rigid, functionally isolated guilds but into partially overlapping metabolic architectures shaped by pathway integration, redox flexibility, and niche adaptation. Diazotrophs and denitrifiers retained distinct core metabolic signatures, yet frequently co-encoded additional nitrogen and carbon metabolisms beyond their canonical roles. Both guilds differ in the breadth of this versatility and, more fundamentally, in how it is coupled to electron transfer, respiration, and cellular redox balance. Diazotrophs encode diverse redox-associated pathways that may support energy generation and nitrogenase activity while also providing routes to consume excess reducing equivalents and buffer imbalances between their production and use^22^. Denitrifiers, by contrast, follow a more respiration-centered strategy, coupling diverse electron donors and detoxification-linked reductions to facultative aerobic respiration and nitrogen-oxide reduction.

This analysis may also point to vestiges of ancient evolutionary history. It is generally agreed that N cycle evolution followed a series of steps moving from an early “reducing” earth dominated by ammonium fluxes to one where available nitrogen became gradually tied up in biomass and deposits, potentially leading to pressure for nitrogen fixation to evolve^38–40^. Later, after atmospheric oxidation, aerobic nitrification came next, and lastly, denitrification evolved to take advantage of the oxidized products of nitrification as an alternative electron acceptor to oxic respiration, thereby completing the loop and also returning N_2_ back into the atmosphere^38–40^.

The key enzyme of diazotrophy, nitrogenase, is highly conserved and ancient^41^ but exhibits sufficient divergence (e.g. in the third codon) to establish trees of diazotrophs by phylogeny and physiology^42^. In the early reducing earth, a predecessor to nitrogenase may have functioned to detoxify compounds like azide and cyanide - small molecules homologous to N_2_ also with triple bonds^39^. Others^43,44^ have suggested it evolved early on in its current function, likely in anaerobic photosynthetic autotrophs, using reduced Fe+ or H_2_ as its electron donor, consistent with genomic observations and arguments we report here.

Separate genetic analyses using molecular clock approximations^38^ also indicate that nitrogenase evolved very early on^42^. The conventional and widely distributed Mo-Fe form in the current environment may have had a common origin before the divergence of the main prokaryotic groups. Alternative scenarios suggest that the nitrogenase system may first have arisen in an ancestral Archaea and moved around among prokaryotic lineages by gene duplication and horizontal gene transfer along with the development of non-Mo dependent forms. In the present analysis of current environments presented here, while diazotrophs of diverse phylogenies are present in a range of environments on the extant earth, methanogenic Archaea appear not to be strongly represented as a contributor to nitrogen fixation in general.

Denitrification is thought to be a much more recent innovation, possibly pre-dating oxic respiration, although this is argued^45,46^. Our comparative genomics analyses highlighted facultative denitrifiers that use oxides of nitrogen as terminal electron acceptors. Their eco-physiological pattern appears more limited than those of diazotrophs, largely using heterotrophic metabolism as their main energy source. DNRA was often encoded in many denitrifiers genomes and is a pathway adjunct to denitrification that is a stronger sink for electrons than denitrification^47,48^. The pathway recycles combined nitrogen within a system as opposed to gaseous end products (i.e., N_2_O and N_2_), as occurs in denitrification.

We introduce the term “nixotrophs” to describe microbial genomes that encode multiple nitrogen transformations. Such multifunctionality may allow organisms to partition nitrogen processing according to environmental conditions (e.g., nitrogen availability, electron donor supply, etc.) and thereby act less as fixed guild markers than as components of a conditional metabolic repertoire. Mixotrophy extends this integration to carbon, linking carbon fixation to nitrogen pathways that reallocate electrons and reducing power across biogeochemical processes. Metabolic complexity was also accompanied by a broader bioenergetic investment, most strongly when nitrogen fixation and denitrification were combined with carbon fixation. This expansion centered on H_2_ and methane oxidation, suggesting that shared inorganic electron donors could link the reductant demands of nitrogenase and autotrophic carbon fixation. Additionally, we demonstrate that complex functions are defined not only by the presence of individual pathways but also by the extent to which nitrogen, carbon, energy, and redox metabolisms are integrated within the same genome.

Because the inferences we make rest on genome-encoded potential, transcriptomic, proteomic, and process-rate measurements are needed to establish when, where, and under what conditions integrated pathways are active in situ. Regardless, our findings support a shift from identifying nitrogen-cycling microorganisms by taxonomy or single-marker genes towards mapping genome-encoded metabolic functional repertoires, which reveal what microbial communities are capable of rather than only which taxa are present. Incorporating this function-resolved view into biogeochemical models will improve our fundamental understanding of global biogeochemistry as well as predictions of nitrogen and carbon cycling under environmental change.

### Online Methods

To investigate the metabolic potential of nitrogen-cycling microorganisms, we first identified relevant genomes across the bacterial and archaeal domains using AnnoTree v2^12^ targeting KEGG orthology (KO) identifiers associated with key nitrogen-cycling enzymes. We retrieved genome sequences from the latest Genome Taxonomy Database (GTDB) release (r226)^13^. Finally, we retrieved 3425 diazotroph genomes (median genome completeness of 99% and genome size 4.31 Mb) and 8072 denitrifiers (median genome completeness of 98% and genome size 3.87 Mb) (Supplementary Fig. 3).

Metabolic profiling was conducted with METABOLIC v4^14^, a genome annotation tool that integrates Hidden Markov Model (HMM)-based searches across KOFAM^49^, TIGRFAM^50^, and curated custom databases to infer functional pathways. Gene annotations were used to assess genome-level metabolic traits, focusing on major energy and carbon transformations. These included sulfur metabolism (e.g., sulfur/sulfide oxidation, sulfite reduction), acetogenic fermentation, oxidative phosphorylation (cytochrome c oxidases), hydrogen metabolism (NiFe hydrogenases), nitrogen transformations (e.g., nitrate reduction, urea hydrolysis), C1 compound oxidation (formaldehyde, methanol, methane), and carbon fixation via Form I Rubisco. Functional abundance and metabolic potential were quantified using the Function_Hit output from METABOLIC.

Nitrogen-cycling functional groups were defined based on key marker enzyme subunits. **Diazotrophs** were identified as genomes that encoded all three core nitrogenase subunits: *nifH*, *nifD*, and *nifK* (and *anfHDK, vnfHDK*). Genomes encoding only *nifH* but lacking *nifD* and *nifK* were categorized as **pseudo-diazotrophs and** removed from the downstream analyses. **Denitrifiers** were classified based on the presence of either *nirK* (copper-containing nitrite reductase) or *nirS* (cytochrome cd_1_-type nitrite reductase). Mixotrophs were categorized as organisms carrying at least one inorganic carbon fixation pathway. Nixotrophs as genomes encoding *nif*HDK or *nir*KS/octR with *nrf*ADH/*nir*BD (dissimilatory nitrite reductase to ammonium).

Each genome was classified into one of seven habitats (Marine, Freshwater, Sediment, Terrestrial, Host associated, Engineered, or Unclassified). To assign habitat classifications, we first retrieved the NCBI BioSample record for every genome and extracted the isolation source, metagenome source, host, and three MixS environment fields along with the GTDB isolation source. Each field was searched for whole-word habitat terms from a 200-word list and conflicts were resolved using a priority order that prioritized undersampled habitats. Water samples that did not provide salinity information were resolved as Freshwater or Marine using their coordinates. This approach classified 87% of genomes, with the remaining 13% Unclassified. All analyses were conducted in R (v4.6.2).

#### Energy index analyses of nitrogen cycling capacities

Genomes were assigned to four mutually exclusive groups from the presence or absence of nitrogen-metabolism marker genes. Exclusive denitrifiers carried *nir*KS/*oct*R but not *nif*HDK (n = 7,427). Exclusive diazotrophs carried *nif*HDK but not *nir*KS/*oct*R (n = 2,351). Nixotrophs carried *nif*HDK, *nir*KS/*oct*R and *nrf*ADH/*nir*BD (n = 810). Mixotrophs carried *nif*HDK and *nir*KS/*oct*R together with at least one carbon-fixation gene (n = 729). The distinct nitrogen-cycling pathway was the number of the six marker sets (*nif*HDK, *nap*AB/*nar*GH, *nir*KS/*oct*R, *nor*BC, *nos*DZ, *nrf*ADH/*nir*BD) present in a genome (0-6). We defined a comprehensive energy index as the number of genes present across nine electron-donor and electron-acceptor or reductant-sink modules: hydrogen uptake and evolution, sulfur oxidation and reduction, methane oxidation and methanogenesis, arsenite oxidation, detoxification respiration (dissimilatory arsenate and perchlorate/chlorate reduction), and dissimilatory metal reduction. To keep the index independent of group assignment, every gene used to define a group was excluded from it.

Differences in energy index among groups were tested with a Kruskal–Wallis test, followed by two-sided Mann–Whitney U-tests for all six pairwise comparisons (Bonferroni-corrected), with Cohen’s d as effect size. Means and 95% confidence intervals (mean ± 1.96 × s.e.m.) were calculated per group within each richness bin. Associations between groups and modules were tested with two-sided Fisher’s exact tests on group-versus-rest 2 × 2 tables for each of the 36 group-module combinations, with Bonferroni correction across all 36 tests. Associations were retained when adjusted P < 0.01 and |log₂ fold-change| ≥ 0.15 [fold-change in module prevalence, group versus rest]; fold-changes were capped at 2.2.

## Acknowledgements

We are grateful to members of the Fulweiler and Segrè labs for helpful feedback and discussions. SC was partially funded through a fellowship of the Boston University Microbiome Initiative. DS acknowledges funding from the NSF C-CoMP Science and Technology Center (OCE-2019589, C-CoMP publication #116) and NSF-BSF grant 2246707. SJB acknowledges funding from the NSF Graduate Research Fellowship Program.

## Data availability statement

The R scripts used for data processing have been deposited to Zenodo (DOI:10.5281/zenodo.25397088).

## Extended data figures

### Metabolic flexibility of diazotrophs and denitrifiers (Chowdhury et al)

**Extended Data Fig. 1:**
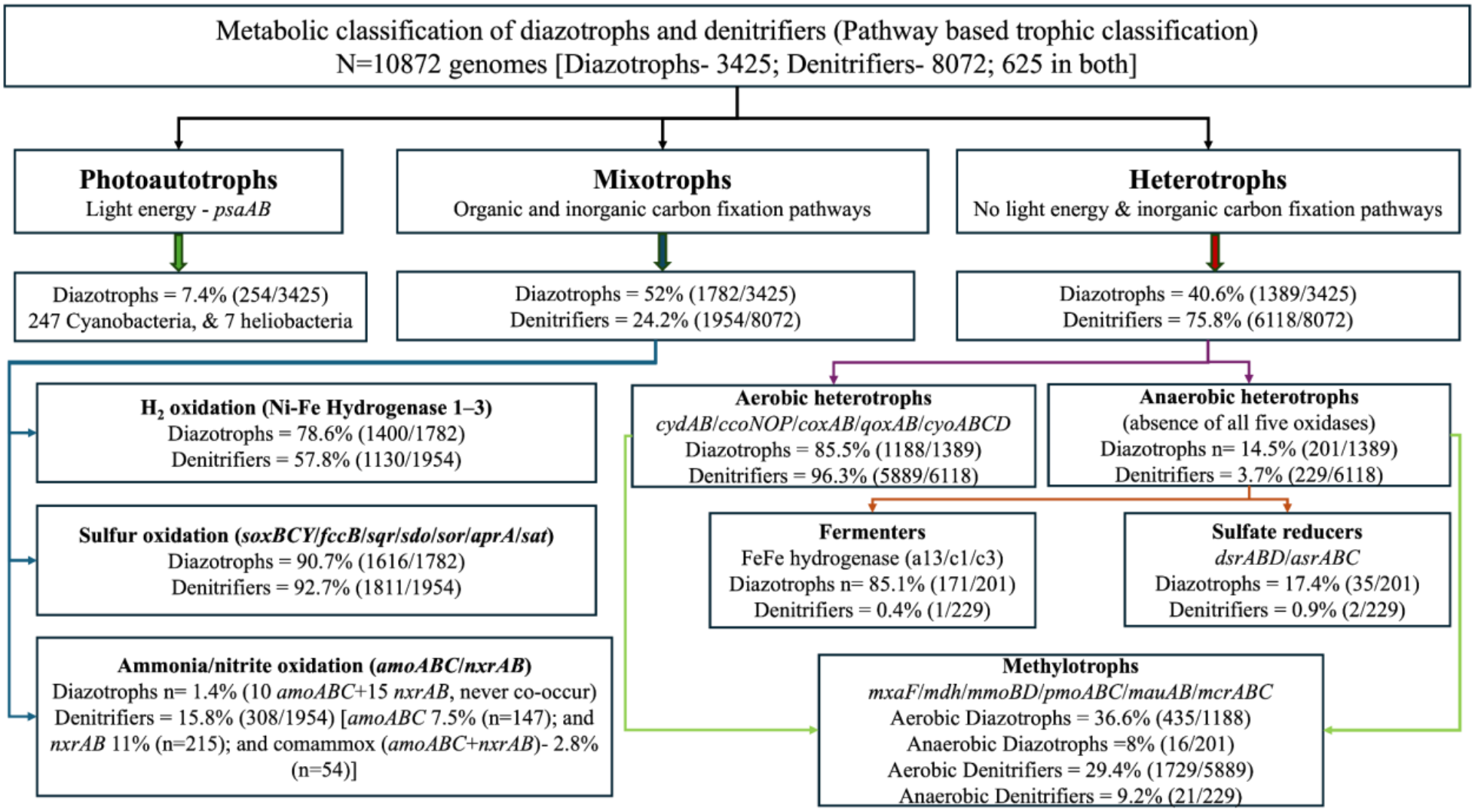
Broader metabolic classification of diazotrophs and denitrifiers. Pathway-based trophic classification of 10,872 prokaryotic genomes (diazotrophs n=3,425; denitrifiers n=8,072) from GTDB r226, annotated using METABOLIC v4.0 with the full KOfam database (module completeness cutoff=0.75). Genomes were assigned to three mutually exclusive trophic categories: photoautotrophs (*psa*AB+); Mixotrophs encoding at least one carbon fixation pathway (Rubisco Form I/II, Wood-Ljungdahl, Reverse TCA, 3HP/4HB, or DC/4HB); and heterotrophs lacking both *psa*AB and any carbon fixation pathway. Within mixotrophs, energy metabolism was characterized by the co-occurrence of H_2_, sulfur, and ammonia/nitrite oxidations. Heterotrophs were further classified into aerobic (presence of any terminal oxidase) and anaerobic (absence of all five oxidases) subgroups; anaerobic heterotrophs were classified as fermenters or sulfate/sulfite reducers, and methylotrophic potential was assessed across both subgroups. Percentages indicate the proportion of genomes within each parent category encoding the indicated pathway.

**Extended Data Fig. 2:**
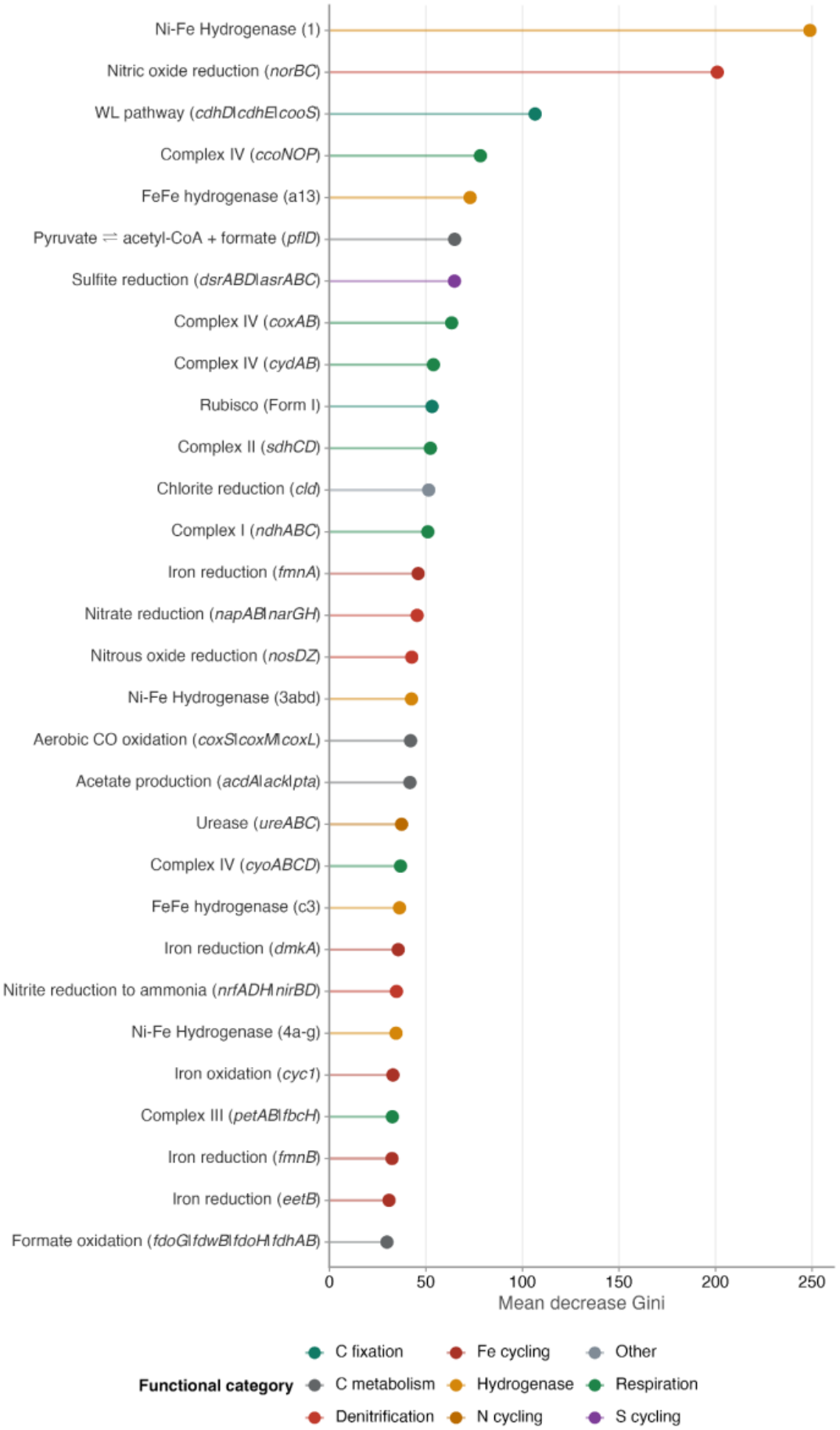
Random Forest classification of diazotrophs and denitrifiers based on metabolic features. Feature importance (mean decrease Gini) for the top 30 metabolic pathway markers discriminating denitrifiers from diazotrophs (n=11497 genomes; ntree=1,000; balanced sampsize=3425 per class; 95% classification accuracy). The definitional markers *nif*HDK and *nir*KS/*oct*R were excluded from model training as they represent the selection criteria for each guild. The remaining features reflect secondary metabolic architecture spanning hydrogenase repertoire, respiratory chain composition, carbon fixation strategy, sulfur cycling, and iron metabolism. Dot color indicates functional category.

**Extended Data Fig. 3:**
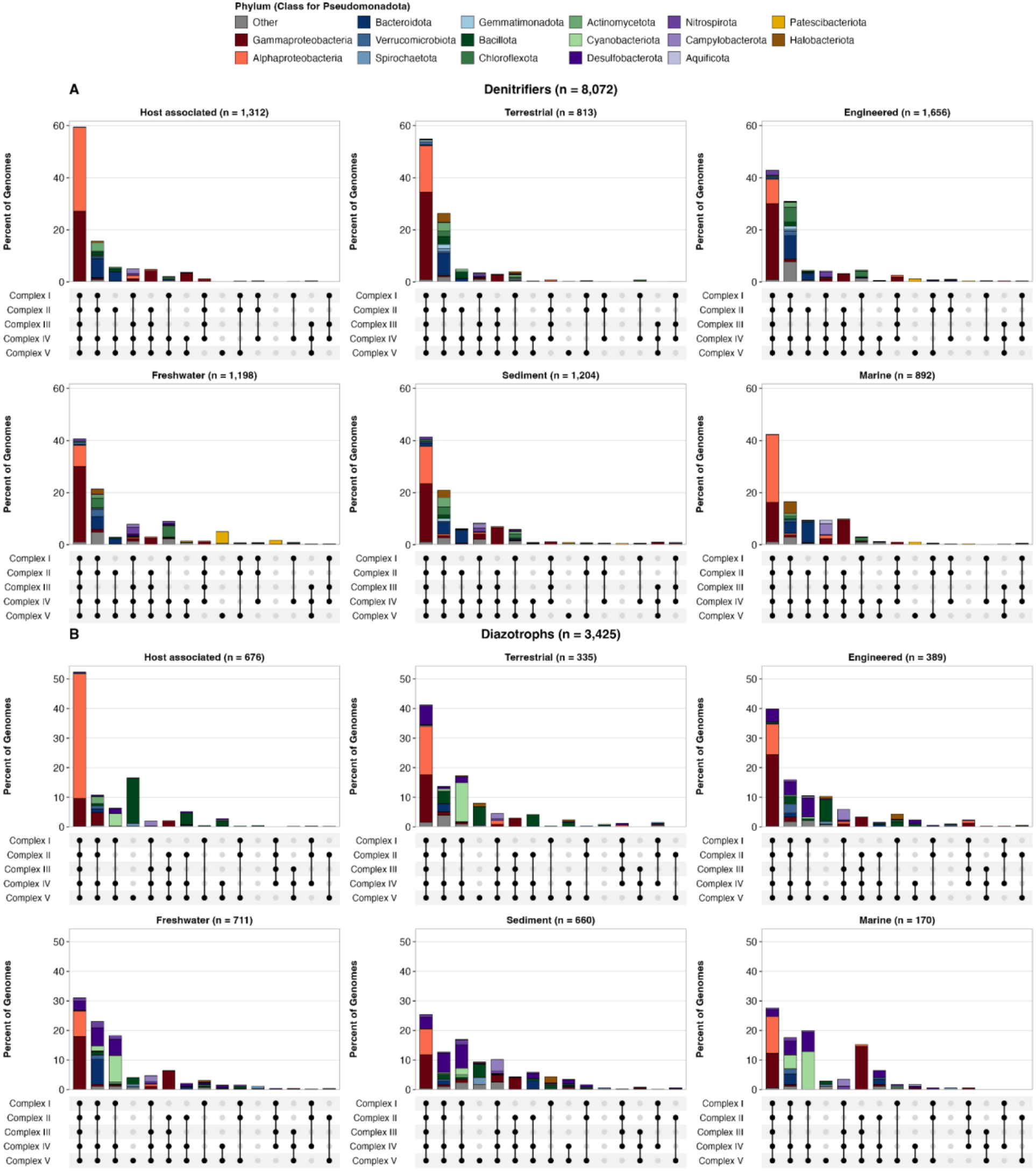
Upset plots of aerobic respiratory complexes in diazotrophs and denitrifiers of individual habitat types by phylogenetic lineages.

**Extended Data Fig. 4:**
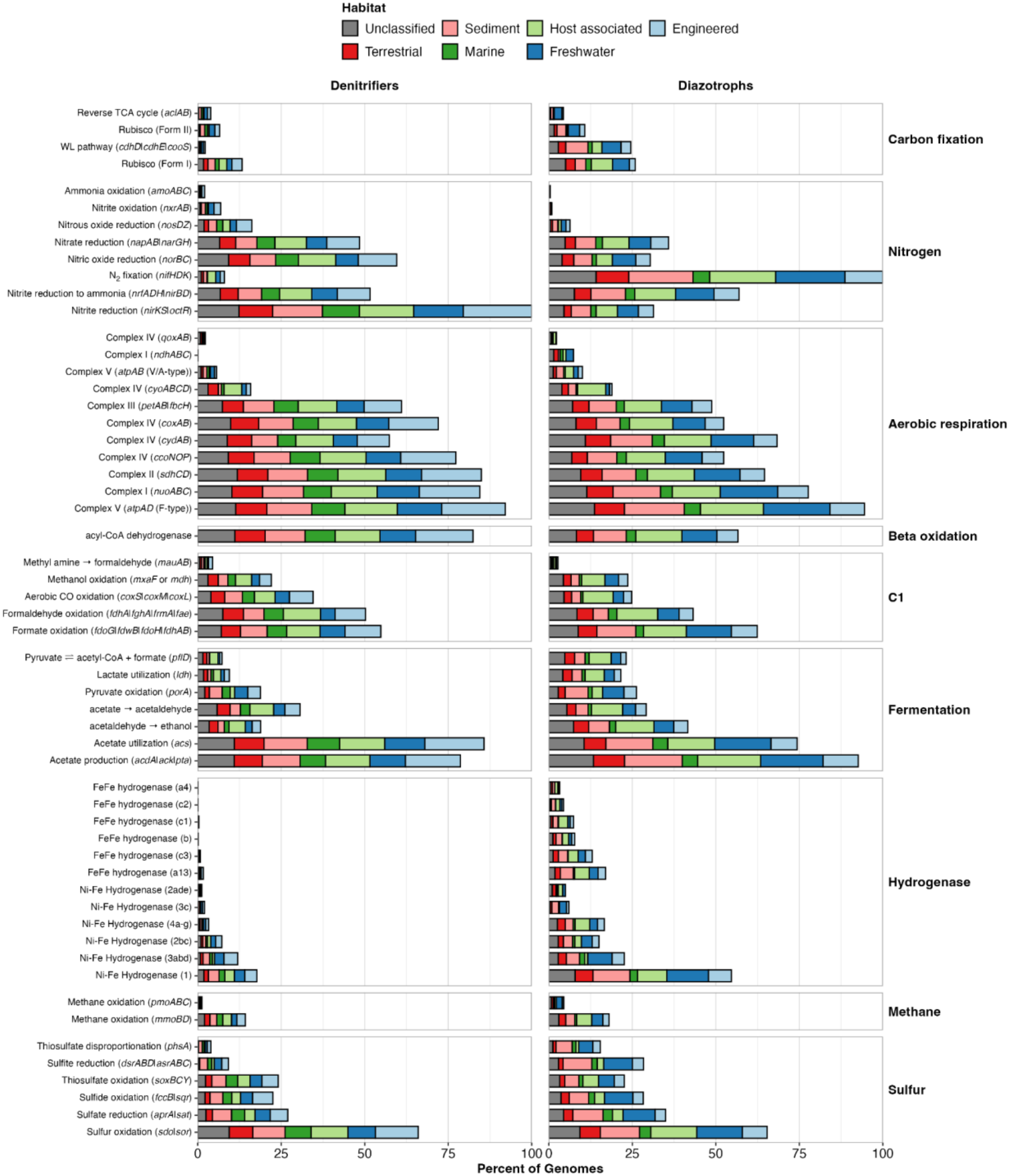
Metabolic capabilities of diazotrophs and denitrifiers across habitats.

**Extended Data Fig. 5:**
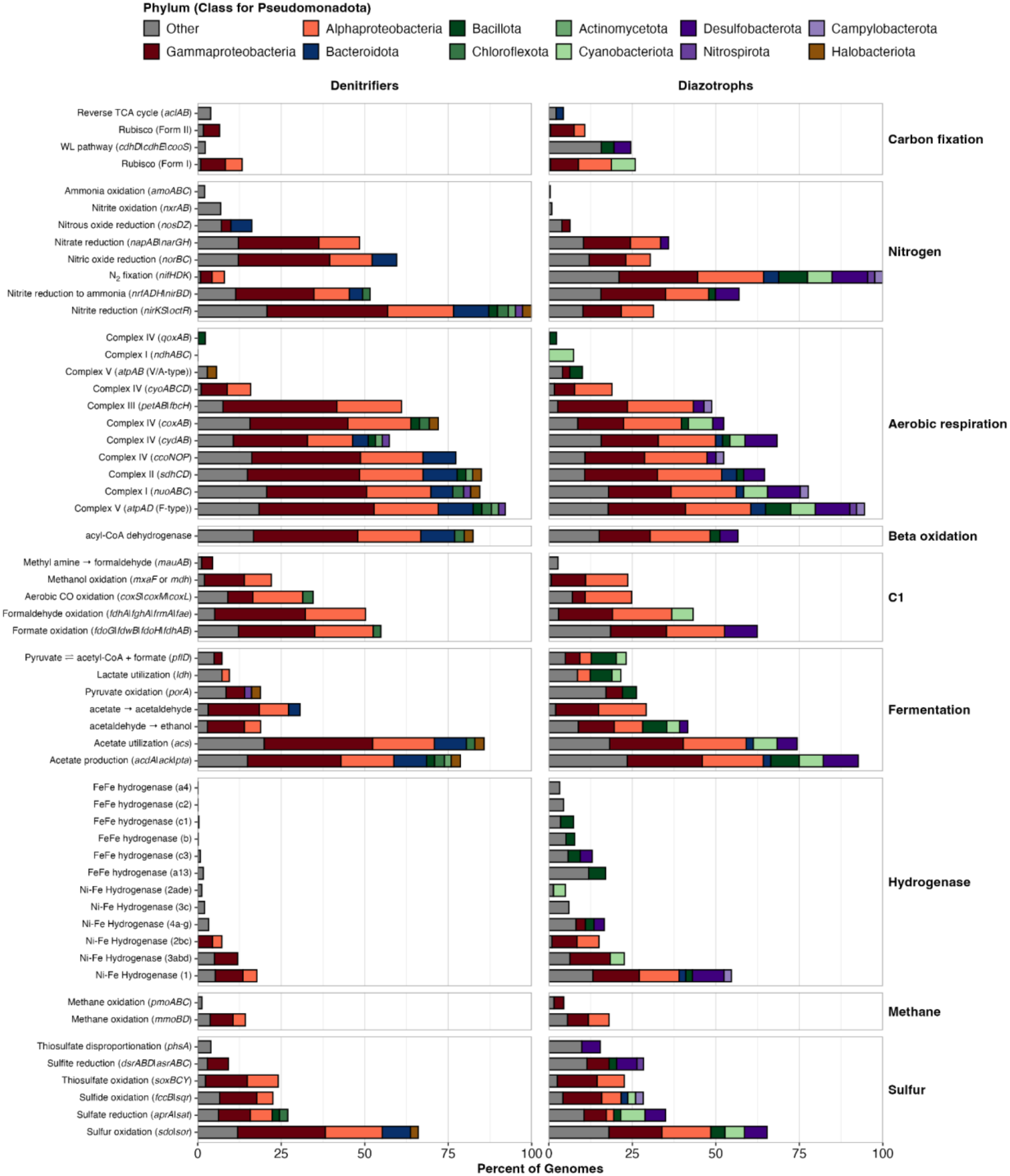
Metabolic capabilities of diazotrophs and denitrifiers across phylogeny.

**Extended Data Fig. 6:**
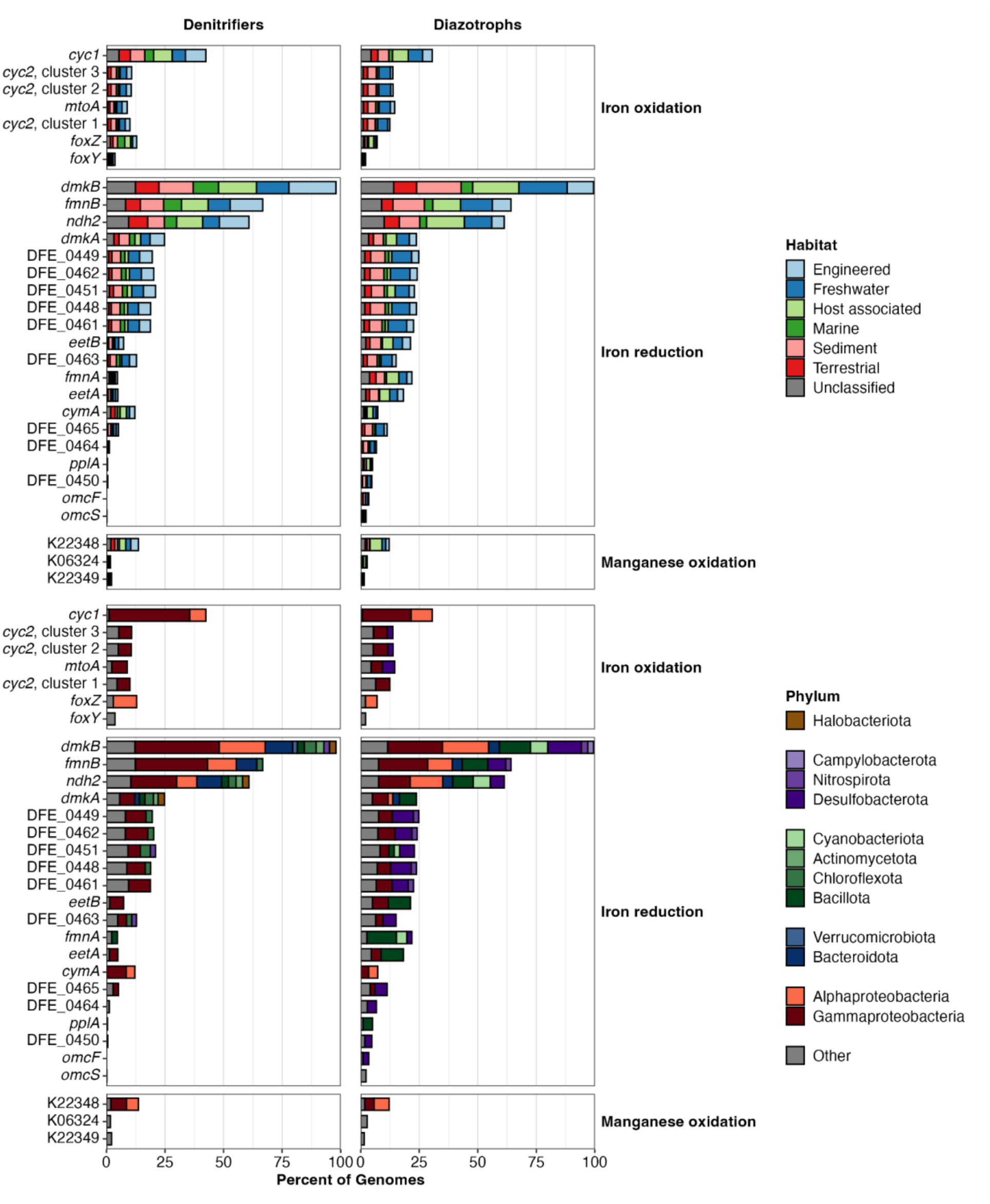
Prevalence of metal-cycling gene in diazotrophs and denitrifiers.

**Extended Data Fig. 7:**
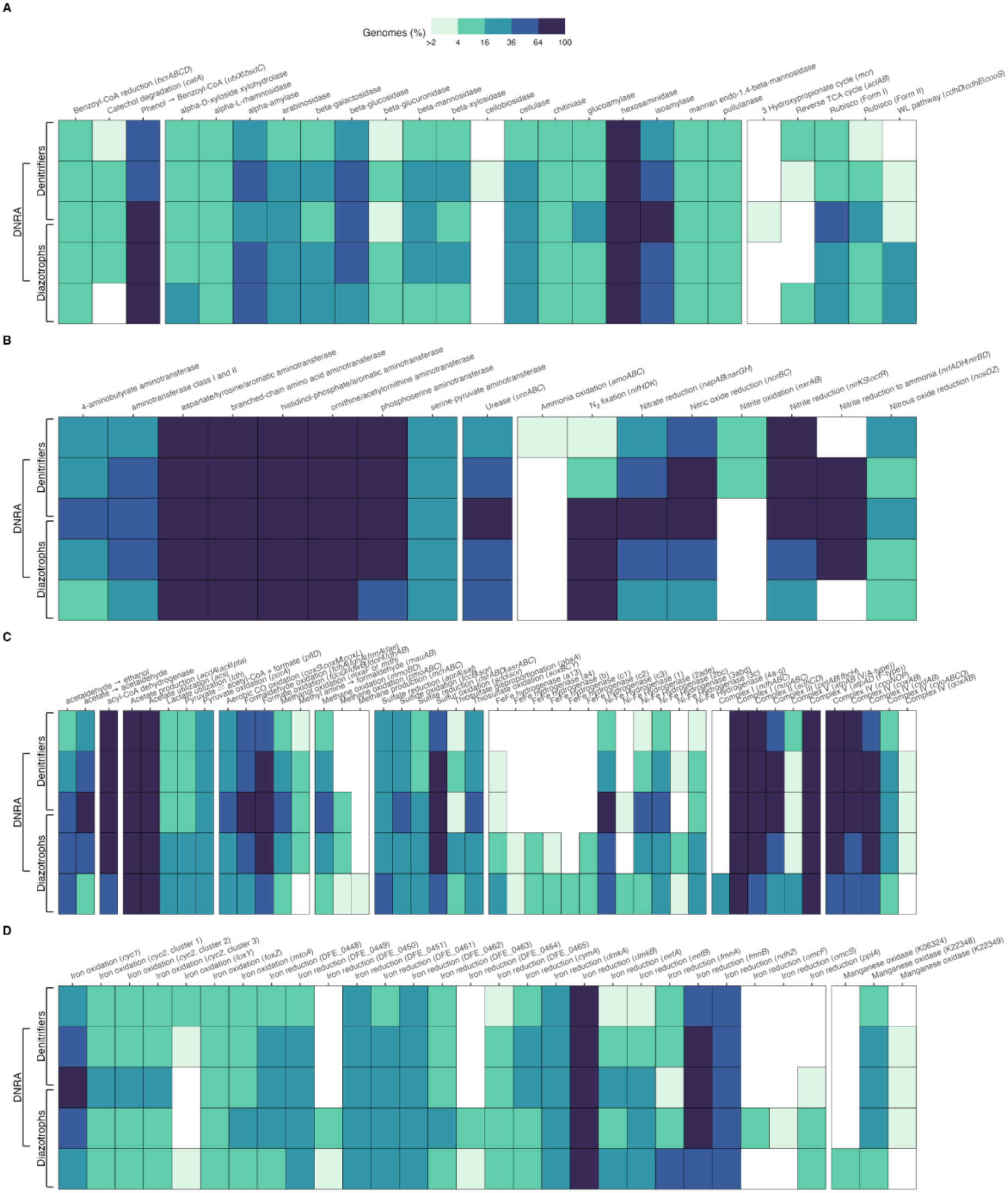
Expanded metabolic breadth of Nixotrophs in their (A) carbon, (B) nitrogen, (C) energy, and (D) metal cycling potential.

**Extended Data Fig. 8:**
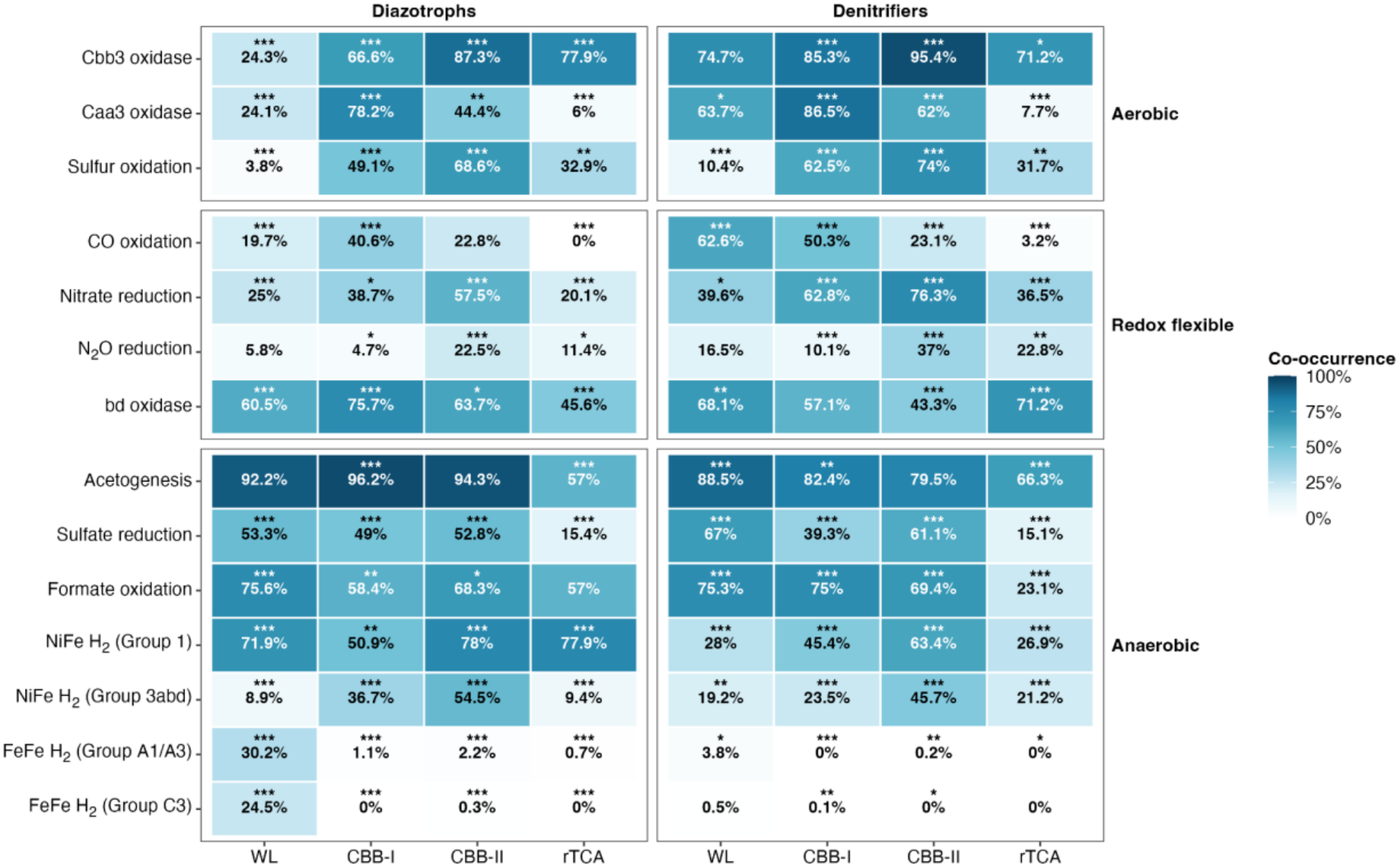
Metabolic coupling of carbon fixation with redox and energy metabolism in diazotrophs and denitrifiers. Heatmap showing the co-occurrence of dominant carbon fixation pathways with key redox and energy metabolism genes of diazotrophs and denitrifiers. Each cell represents the percentage of genomes encoding a given carbon fixation pathway (columns) that also encode the indicated redox or energy metabolism gene (rows). Carbon fixation pathways shown are the Wood-Ljungdahl pathway (WL), Calvin-Benson-Bassham cycle using Rubisco Form I (CBB-I) and Form II (CBB-II), and the Reverse TCA cycle (rTCA). Redox and energy metabolism genes are grouped into three functional categories: aerobic (terminal oxidases and sulfur oxidation), redox flexible (CO oxidation, nitrate and N_2_O reduction, bd oxidase), and anaerobic (acetogenesis, sulfate reduction, formate oxidation, NiFe and FeFe hydrogenases). Color intensity indicates co-occurrence percentage from 0% (white) to 100% (dark teal). Significance of enrichment or depletion relative to the genome-wide background rate was assessed by Fisher’s exact test; red asterisks indicate statistical significance (*** p<0.001, ** p<0.01, * p<0.05). All pathway and gene annotations are derived from METABOLIC v4.0 using the full KOfam database with a module completeness cutoff of 0.75.

