## supplementary information for "Metabolic flexibility of diazotrophs and denitrifiers"

This file includes:

Supplementary Text

Figs. S1 to S3

#### Supplementary Text

Before diving deeper into the metabolic characteristics of each subcategory, it is helpful to provide an overview of the major trends we identified (Extended Data Fig. S1). Some of these trends corroborate and expand previous knowledge, while others suggest previously unknown coupling of metabolic functions within specific prokaryotes. Both chemoautotrophic diazotrophs and denitrifiers use reduced sulfur as electron donors, consistent with prior evidence[1,2]. Hydrogen oxidation appears prevalent in diazotrophs, as NiFe hydrogenases help in recycling the $H_2$ molecule produced by nitrogenase[3]. Denitrifiers largely use aerobic respiration, with denitrification functioning as a facultative pathway when dissolved oxygen ($O_2$) is unavailable, and these organisms switch to using nitrate/nitrite as terminal electron acceptors[4]. In contrast to denitrifiers, diazotrophs appear to have the potential to use anaerobic heterotrophic metabolisms, including fermentation (e.g., *Bacilliota*; fermentation and $H_2$ disposal by FeFe hydrogenases) and sulfate reduction (e.g., *Desulfobacteriota*; $SO_4^{2-}$ as terminal electron acceptor). Methylotrophy linked to nitrogen fixation and denitrification was shared between aerobic and anaerobic heterotrophs but was prevalent under aerobic conditions, where it reflected methane, methanol, and methylamine oxidation. In diazotrophs, the anaerobic fraction of methylotrophy was dominated by methane production by methanogenic archaea (*Halobacteriota* and *Methanobacteriota*), suggesting the coupling between methanogenesis and nitrogen fixation despite the high energetic cost[5].

##### ***Urea hydrolysis as an auxiliary nitrogen-scavenging strategy***

Urea utilization is moderately present in both diazotrophs (42%) and denitrifiers (36%) (Figure 1), providing an auxiliary source of nitrogen and electrons through hydrolysis to ammonia and $CO_2$. Genes encoding urease and urea transporters enable assimilation into central carbon and nitrogen metabolism, integrating with energy-linked fluxes to reinforce metabolic flexibility under dynamic environmental conditions[6]. Because urea provides a readily assimilable reduced nitrogen source, ureolysis may alleviate reliance on energetically intensive nitrogen acquisition pathways, enabling redistribution of cellular reducing power and ATP toward maintenance metabolism, respiration, and environmental stress adaptation[7,8].

##### ***Acetate metabolism couples fermentative carbon flow to energy conservation and redox balance***

Acetate production and assimilation were common in both guilds (Fig. 1), indicating a central role in linking carbon flow, ATP generation, and redox balance under fluctuating $O_2$ conditions[9]. This flexibility is mediated by the reversible acetate-acetyl-CoA node, involving phosphate acetyltransferase (Pta), acetate kinase (AckA) and acetyl-CoA synthetase (Acs), which enable acetate excretion during overflow metabolism or assimilation when organic acids serve as carbon sources[10]. Fermentative overflow can generate excess reducing equivalents that may be dissipated via FeFe hydrogenases through $H_2$ evolution, linking carbon overflow to hydrogen-based redox disposal. In denitrifiers, acetate can serve as both an electron donor and carbon/ATP source under

$O_2$ limitation, supporting facultative respiratory metabolism[9]. In heterotrophic diazotrophs, particularly in soil and rhizosphere environments, acetate-derived acetyl-CoA provides carbon and reducing power for biosynthetic pathways that support redox balancing during BNF and, where present, $CO_2$ assimilation. Acetate and other short-chain fermentation products are common in anoxic systems where diazotrophs and methanogenic archaea co-occur, linking fermentative carbon flow to coupled carbon-nitrogen cycling in $O_2$-limited environments[11].

##### ***C1 metabolism reflects formaldehyde detoxification rather than methylotrophic carbon assimilation***

Methanol and formaldehyde oxidation were highly prevalent in both diazotrophs and denitrifiers (Fig. 1), indicating a capacity to process reactive one-carbon (C1) intermediates generated by central metabolism and environmental exposure[12]. Formaldehyde oxidation likely functions as a detoxification hub, mitigating toxicity from S-Adenosylmethione (SAM)-dependent methylation, oxidative stress and other redox-linked processes associated with BNF and denitrification[13,14]. By contrast, methanol oxidation requires specialized PQQ-dependent enzymes (MxaF/XoxF) and metal cofactors and is largely associated with facultative methylotrophs exposed to environmental methanol inputs[15,16]. Consistent with this substrate- and $O_2$-linked niche, methylotrophy-associated pathways were more prevalent in aerobic heterotrophic diazotrophs and denitrifiers than in other lifestyle categories (Extended Data Fig. 1). The low prevalence of methylamine, formate, and CO oxidation pathways further indicates that C1 metabolism in these organisms is substrate-specific and niche-dependent rather than broad methylotrophic capacity[16].

### Supplementary Figures

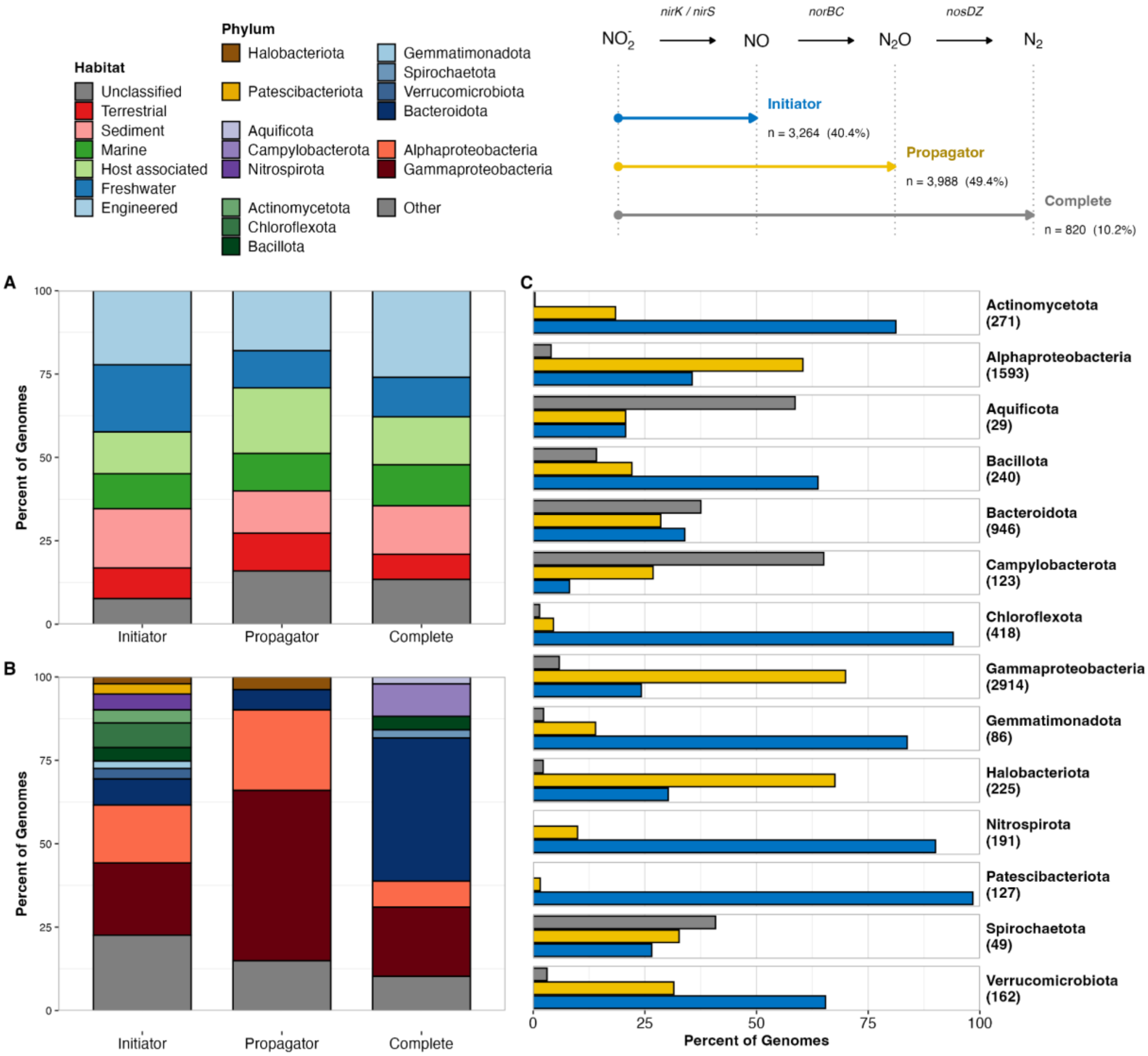


Fig. S1: Denitrification is a community effort, showing partial denitrifiers are more common than complete denitrifiers

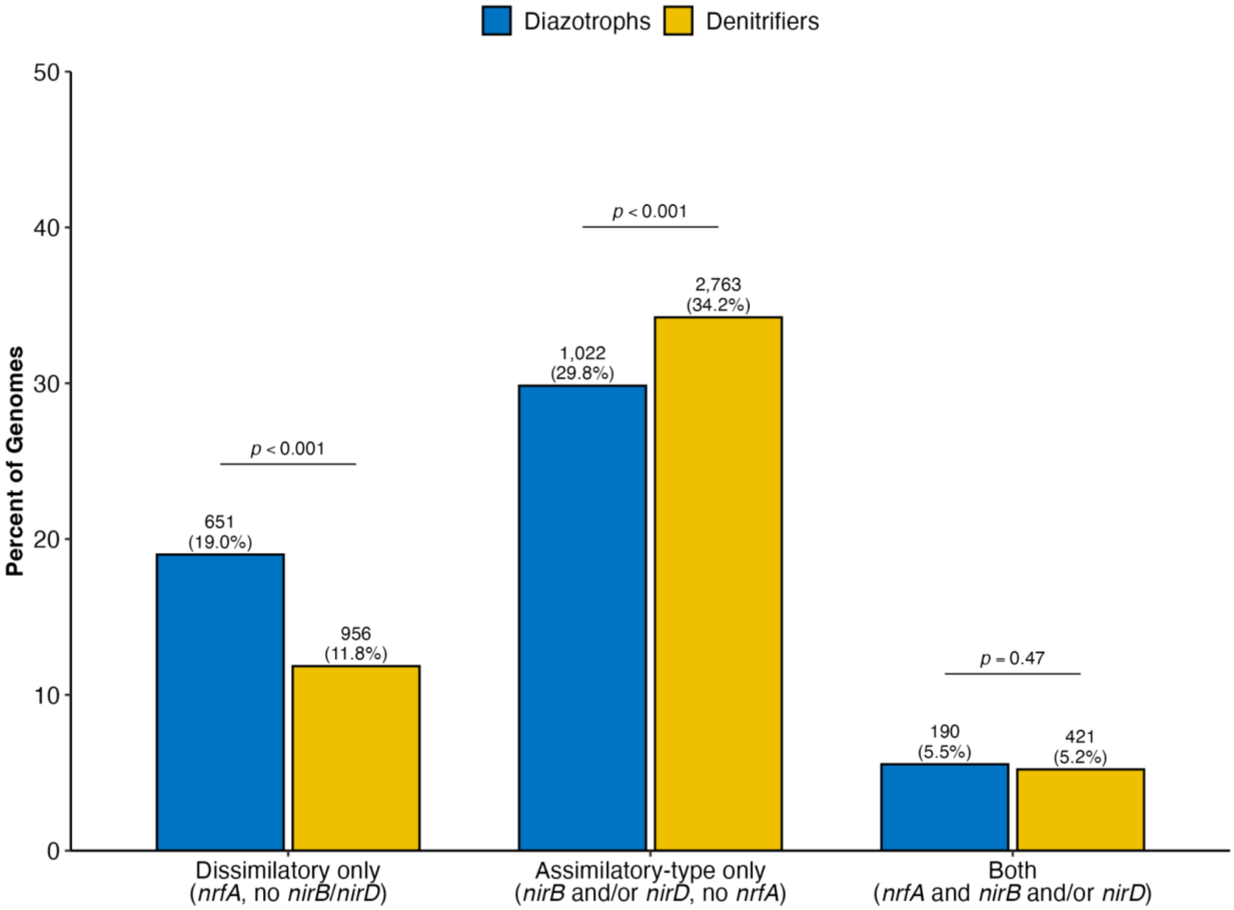


Fig. S2: Nitrite reduction potential of diazotrophs and denitrifiers

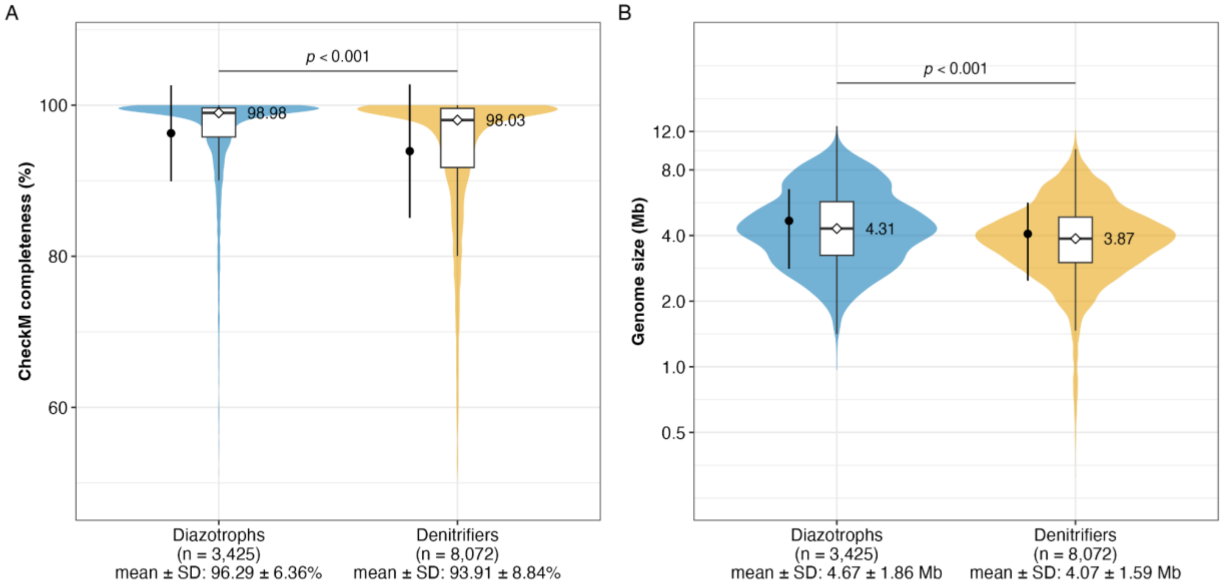


Fig. S3: Genome completeness and size
